# Excited-State Quenching and Aggregation Contribute to Cu^2+^-Induced Fluorescence Inhibition in the Fluorescent Protein Venus

**DOI:** 10.64898/2026.12.23.776579

**Authors:** Ti Wu, Ryosuke Nakashima, Yuki S. Kato, Mitsuru Hattori, Tetsuichi Wazawa, Kunihiko Nishino, Takeharu Nagai

## Abstract

Cu^2+^ inhibits fluorescence in diverse fluorescent proteins, yet the underlying molecular mechanisms remain unclear. Here, we integrate photophysical characterization, structural analysis, and structure-guided mutagenesis to investigate Cu^2+^-induced fluorescence inhibition using Venus as a model. Our results show that Cu^2+^ enhances non-radiative decay of the excited state without substantial structural perturbation of the protein or chromophore. Furthermore, we found that fluorescence loss at higher Cu^2+^ concentrations could not be fully explained by accelerated excited-state decay alone, with subsequent analyses revealing a contribution from Cu^2+^-induced aggregation. Surface Cu^2+^ coordination was implicated in both excited-state quenching and protein aggregation, as further supported by mutational analysis. Cu^2+^ shortened the fluorescence lifetime of Venus and lowered its quantum yield, with the estimated non-radiative decay rate constant increasing substantially while the radiative rate constant changed little. At higher Cu^2+^ concentrations, fluorescence intensity decreased more substantially than fluorescence lifetime, and this divergence coincided with the appearance of light-scattering aggregates whose removal partially restored the quantum yield. Based on these findings, we propose a dual mechanism involving binding-associated excited-state quenching and aggregation-associated fluorescence loss, with their relative contributions depending on Cu^2+^ concentration.

## 1 INTRODUCTION

Fluorescent proteins have become indispensable genetically encoded reporters for visualizing gene expression, protein localization, and dynamic cellular processes in living systems ^[1,2]^. Advances in protein engineering have expanded their spectral diversity, enabling multicolor fluorescence imaging and the development of various biosensors for monitoring molecular interactions and biochemical activities ^[3,4]^. The performance of these fluorescent reporters depends not only on their brightness but also on the consistency of their fluorescence emission under experimental conditions ^[5,6]^. Therefore, the stability of fluorescence signals is crucial for accurate biological imaging and reliable measurements using fluorescent protein reporters.

Copper (Cu) is an essential transition metal involved in many biological processes, including electron transfer and enzymatic catalysis ^[7–9]^. However, disruption of Cu homeostasis can impair cellular functions, while excessive Cu can adversely affect protein structure and function through aberrant metal coordination and oxidative damage ^[10–12]^. Notably, Cu^2+^ has been reported to markedly inhibit the fluorescence emission of several fluorescent proteins. Early studies demonstrated Cu^2+^-induced fluorescence inhibition in GFP variants engineered with metal-binding sites ^[13–15]^. Subsequent work revealed that DsRed exhibits pronounced fluorescence quenching upon Cu^2+^ addition, demonstrating that Cu^2+^ sensitivity could also be an intrinsic property of fluorescent proteins ^[16]^. Such fluorescence inhibition may interfere with precise fluorescence imaging and also compromise the reliability of fluorescence-based biosensor readouts. Conversely, this fluorescence inhibition property has been exploited to develop Cu^2+^-responsive probes, using both naturally Cu^2+^-responsive fluorescent proteins and engineered variants with enhanced metal-binding capabilities ^[17–19]^.

Several studies have sought to elucidate the mechanisms underlying Cu^2+^-induced fluorescence inhibition in fluorescent proteins. Rahimi et al. (2008) investigated this behavior of DsRed variants and proposed a static quenching mechanism involving the formation of nonfluorescent Cu^2+^-protein complexes, based on temperature-dependent Stern-Volmer analysis and absorption spectroscopy ^[20]^. Hötzer et al. (2011) examined the Cu^2+^-induced fluorescence lifetime changes in His_6_-tagged GFP and proposed Förster resonance energy transfer (FRET) from the excited chromophore to the Cu^2+^–histidine complex as the primary quenching mechanism ^[21]^. A similar decrease in fluorescence lifetime was also reported for the flavin-binding fluorescent protein CreiLOV ^[22,23]^. Beyond FRET, electron transfer has also been proposed as a possible mechanism of Cu^2+^-induced fluorescence quenching in a histidine-rich GFP variant ^[24]^. Besides these photophysical investigations, structural studies have provided insights into the molecular interactions between Cu^2+^ and fluorescent proteins ^[25]^. Kim et al. (2016) investigated the structural basis of metal-induced fluorescence inhibition in Dronpa and identified several Cu^2+^-binding sites involving surface-exposed histidine residues ^[26]^. In a subsequent study of ZsYellow, fluorescence inhibition was observed following Cu^2+^ treatment, although no identifiable Cu^2+^-binding sites were resolved in the crystal structure ^[27]^. Despite these advances, the molecular mechanisms underlying Cu^2+^-induced fluorescence inhibition remain incompletely understood. In particular, the relationship between changes in excited-state decay kinetics and fluorescence intensity loss, as well as the relationship between the structural basis and the fluorescence inhibition have not been systematically established. Furthermore, the potential contributions of Cu^2+^-mediated intermolecular interactions to the overall fluorescence loss remain poorly understood ^[28]^. Therefore, an integrated investigation combining fluorescence photophysics, structural analysis, and intermolecular interactions is needed to elucidate the mechanisms underlying Cu^2+^-induced fluorescence inhibition.

In this study, we systematically investigated the mechanisms underlying Cu^2+^-induced fluorescence inhibition in fluorescent proteins, using Venus as a primary model ^[29,30]^. By combining photophysical measurements, structural analysis, and mutagenesis, we examined how excited-state decay processes, Cu^2+^ coordination, and intermolecular interactions contribute to the observed fluorescence inhibition. Taken together, these analyses provide an integrated understanding of Cu^2+^-induced fluorescence inhibition and propose a mechanistic model to explain its concentration-dependent behavior.

## 2 RESULTS

### 2.1 Cu^2+^ broadly inhibits fluorescence across distinct fluorescent proteins

To investigate the effects of Cu^2+^ on fluorescent protein emission, we first examined four representative spectrally distinct fluorescent proteins: mTurquoise2, EGFP, Venus, and mScarlet-I (Supplementary Fig. 1a). All four proteins exhibited concentration-dependent decreases in fluorescence intensity upon Cu^2+^ addition, although the extent and concentration dependence of fluorescence inhibition varied among the proteins (Fig. 1a,b). Consistent with these measurements, fluorescence imaging revealed a marked reduction in emission from all four protein solutions following the addition of 1 mM Cu^2+^ (Fig. 1c). We next evaluated the effects of different divalent metal ions on the fluorescence of these proteins. Among the metal ions tested, Cu^2+^ produced a pronounced decrease in fluorescence intensity across all four proteins, whereas the other metal ions generally showed no substantial effects under the same experimental conditions (Fig. 1d). Together, these results demonstrate that Cu^2+^ induces fluorescence inhibition across spectrally distinct fluorescent proteins, although the extent of inhibition varies among them. To further investigate the molecular basis of this phenomenon, we selected Venus as a model for subsequent photophysical and structural analysis.

**Figure 1.**
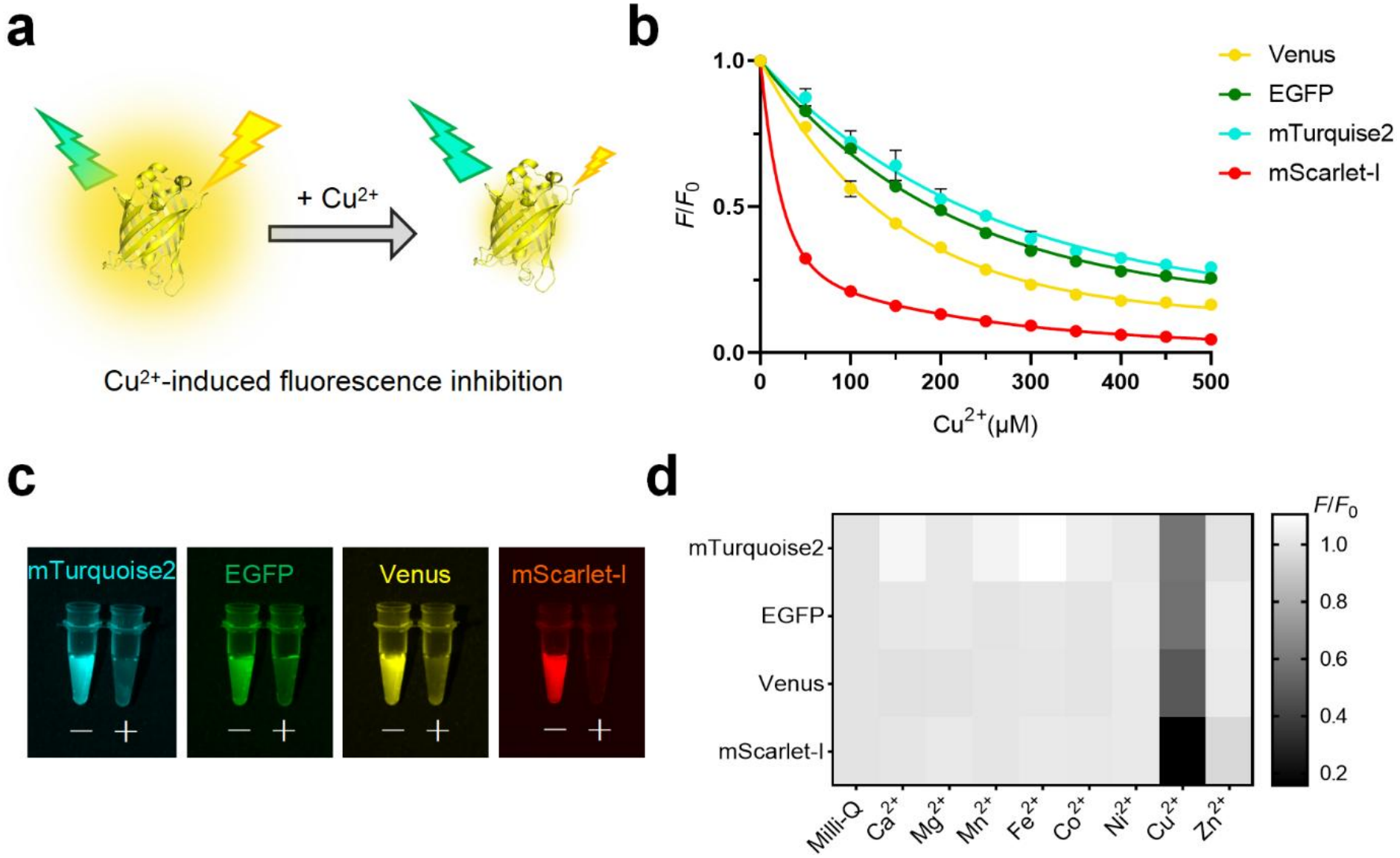
Cu^2+^-induced fluorescence inhibition of fluorescent proteins. (a) Schematic diagram of fluorescence inhibition upon Cu^2+^ addition. (b) Cu^2+^ concentration-dependent fluorescence responses of 4.5 μM purified Venus, EGFP, mTurquoise2, and mScarlet-I. Fluorescence intensities are normalized to the corresponding values in the absence of Cu^2+^ (*F*/*F*_0_). Solid lines represent fits to a two-phase exponential decay model (*n*=4). (c) Representative fluorescence images of 4.5 μM purified Venus, EGFP, mTurquoise2 and mScarlet-I solutions in the absence (-) and presence (+) of 1 mM Cu^2+^, taken using a fluorescence imaging system. Grayscale images were pseudocolored with the fluorescence emission colors, respectively. (d) Heatmap of normalized fluorescence intensities (*F*/*F*_0_) of 0.9 μM purified proteins following treatment with different divalent metal ions, each at 100 μM (*n*=3).

### 2.2 Cu^2+^ increases non-radiative excited-state decay in Venus

To further understand the mechanism underlying Cu^2+^-induced fluorescence inhibition, we investigated the photophysical properties of Venus as a model. First, to determine whether Cu^2+^ affects the excited-state dynamics of Venus, we measured its fluorescence decay profiles at different Cu^2+^ concentrations. Time-resolved fluorescence measurements revealed progressively faster fluorescence decay with increasing Cu^2+^ concentrations (Fig. 2a). The fluorescence decay profiles were fitted using a single-exponential model to determine the fluorescence lifetime (*τ*). The resulting lifetimes decreased in a Cu^2+^ concentration-dependent manner, demonstrating that Cu^2+^ accelerates the depopulation of the emissive excited state of Venus (Fig. 2b). We further compared the relative changes in fluorescence intensity (*F*/*F*_0_) and fluorescence lifetime (*τ*/*τ*_0_) over the same Cu^2+^ concentration range. Notably, both parameters showed nearly parallel decreases at lower Cu^2+^ concentrations (≤50 μM) (Fig. 2b). However, at higher Cu^2+^ concentrations, fluorescence intensity decreased more substantially than fluorescence lifetime, with the difference becoming increasingly pronounced as Cu^2+^ concentration increased. This divergence suggests that changes in excited-state decay kinetics alone may not fully account for the overall fluorescence loss.

**Figure 2.**
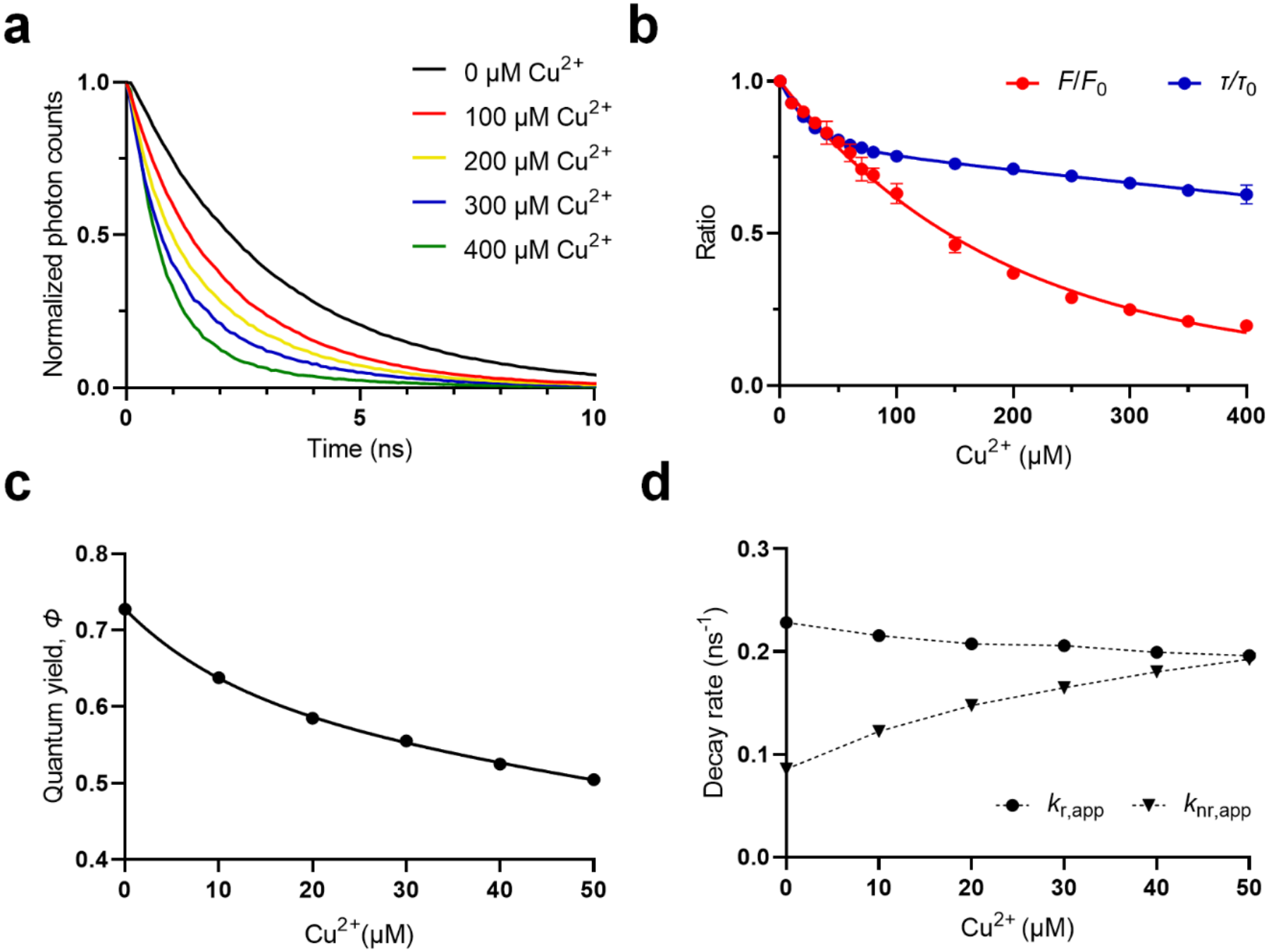
Cu^2+^ induces excited-state quenching of Venus with enhanced non-radiative decay. (a) Representative fluorescence decay curves of Venus at different Cu^2+^ concentrations, fitted with a single-exponential decay model. The decays were aligned to their maximum and normalized to their peak photon counts. (b) Cu^2+^ concentration-dependent changes in the relative fluorescence intensity (*F*/*F*_0_, red) and fluorescence lifetime (*τ*/*τ*_0_, blue) of Venus. *F*_0_ and *τ*_0_ represent the corresponding values in the absence of Cu^2+^. Solid lines represent fits to a two-phase exponential decay model. (c) Fluorescence quantum yield (*Φ*) of Venus at different Cu^2+^ concentrations. Solid lines represent fits to a two-phase exponential decay model. (d) Cu^2+^ concentration-dependent changes in the apparent radiative (*k*_r,app_) and non-radiative (*k*_nr,app_) decay rate constants of Venus, calculated from the mean quantum yield (*Φ*) and mean fluorescence lifetime (*τ*). Error bars show propagated standard errors and are obscured by symbols. Venus concentration was 4.5 μM in all experiments and data in b and c were obtained from three independent samples (*n*=3).

To further characterize the excited-state relaxation processes responsible for fluorescence inhibition, we measured the fluorescence quantum yield (*Φ*) of Venus in the presence of different Cu^2+^ concentrations. The quantum yield decreased progressively upon Cu^2+^ addition (Fig. 2c), indicating a reduction in the efficiency of fluorescence emission following light absorption. Because fluorescence lifetime reflects the overall excited-state decay rate, whereas quantum yield describes the fraction of excited-state relaxation occurring through radiative emission, their combined analysis provides information about the relative contributions of radiative and non-radiative decay pathways. Accordingly, we estimated the apparent radiative (*k*_r,app_) and non-radiative (*k*_nr,app_) decay rate constants using *k*_r,app_ = *Φ/τ* and *k*_nr,app_ = (1 - *Φ*)/*τ*, respectively. This analysis revealed a substantial increase in the estimated apparent non-radiative decay rate constant with increasing Cu^2+^ concentration, whereas the apparent radiative decay rate constant exhibited comparatively minor changes (Fig. 2d).

These results indicate that Cu^2+^-induced fluorescence inhibition in Venus is accompanied by accelerated excited-state relaxation, predominantly reflected in an increased effective non-radiative decay rate. The simultaneous reduction in fluorescence lifetime and quantum yield supports an excited-state quenching contribution to the Cu^2+^-induced fluorescence inhibition. Nevertheless, the disproportionately large decrease in fluorescence intensity relative to fluorescence lifetime suggests that additional Cu^2+^-dependent processes may contribute to the overall fluorescence loss. We therefore next examined whether Cu^2+^ induces physical changes in Venus solutions that could influence their fluorescence properties.

### 2.3 Cu^2+^-induced aggregation contributes to additional fluorescence loss in Venus

The larger decrease in fluorescence intensity than in fluorescence lifetime observed at higher Cu^2+^ concentrations suggested that Cu^2+^-induced fluorescence inhibition could not be explained solely by accelerated excited-state decay of the emissive population. We therefore examined whether Cu^2+^ also alters the physical state of Venus in solution. Upon Cu^2+^ addition, Venus solutions showed visible changes in appearance, and their absorption spectra exhibited increased apparent baseline absorbance, consistent with enhanced turbidity and light scattering (Supplementary Fig. 2). To quantify this effect, we measured the apparent absorbance at 400 nm (A_400_). The A_400_ remained near baseline at Cu^2+^ concentrations up to 50 μM but began to increase at approximately 100 μM and continued to rise at higher concentrations (Fig. 3a). Notably, this increase coincided with the growing divergence between fluorescence intensity and lifetime observed in Fig. 2b, suggesting that aggregation-associated processes may contribute to the additional fluorescence loss at higher Cu^2+^ concentrations.

**Figure 3.**
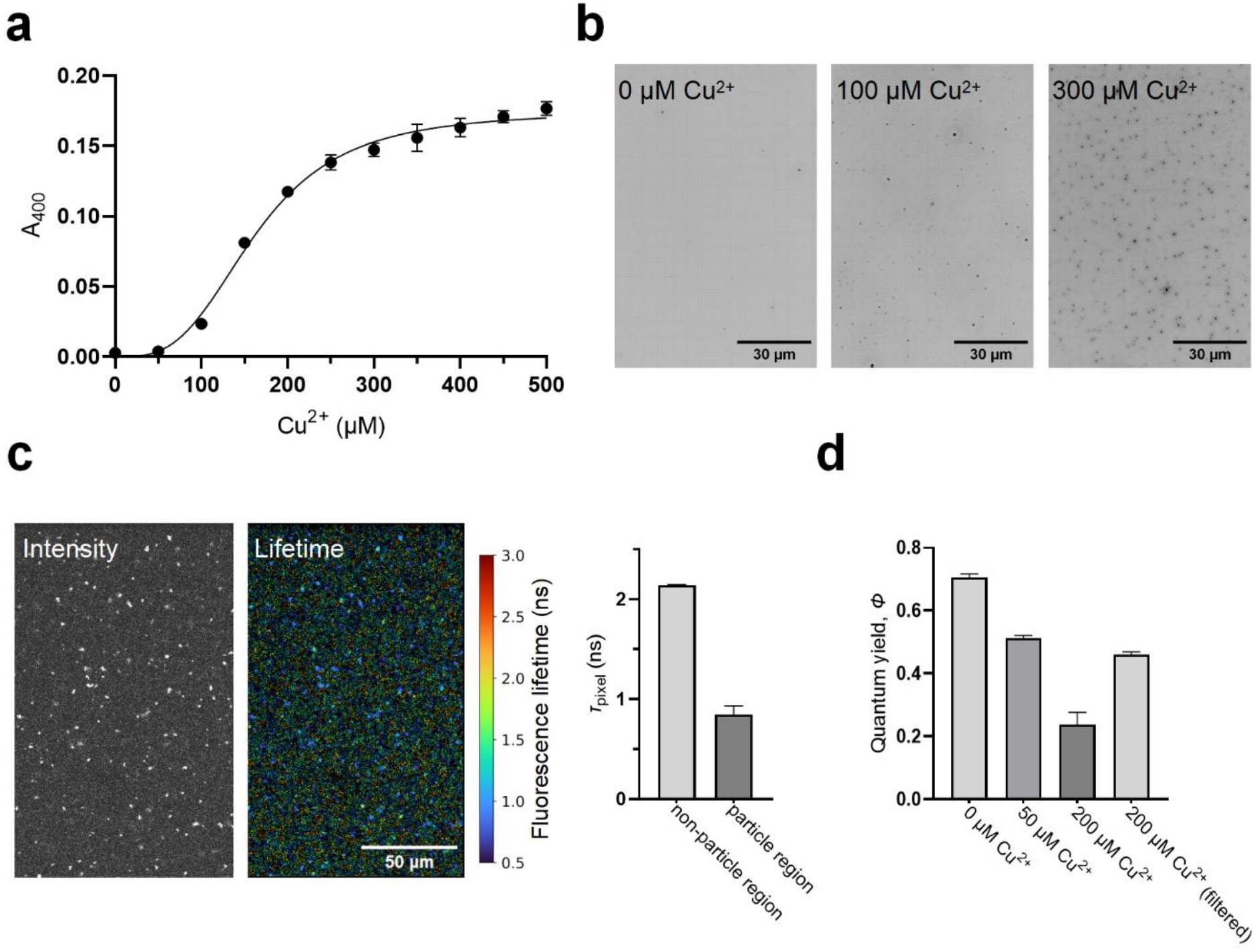
Cu^2+^ induces concentration-dependent aggregation that contributes to additional fluorescence loss. (a) Absorbance at 400 nm (A_400_) as a function of Cu^2+^ concentration. The solid line represents a four-parameter logistic fit. (b) Dark-field microscopy images of Venus solutions containing 0, 100, and 300 μM Cu^2+^. Images are displayed with an inverted LUT. Scale bars, 30 μm. (c) Fluorescence intensity image (left) and corresponding fluorescence lifetime image (right) of Venus in the presence of 200 μM Cu^2+^. Scale bar, 50 μm. Pixel-wise fluorescence lifetime (*τ*_pixel_) measured in the non-particulate and particle regions were analyzed within the same images. (d) Fluorescence quantum yields (*Φ*) of Venus in the presence of 0, 50, 200 μM Cu^2+^, and the sample containing 200 μM Cu^2+^ after centrifugation and filtration to remove the aggregated particles. Venus concentration was 4.5 μM in all experiments and data were obtained from three independent samples (*n*=3).

We next used dark-field microscopy to directly visualize Cu^2+^-induced aggregated particles. In the absence of Cu^2+^, few particles were detected, whereas distinct particles appeared at 100 μM Cu^2+^ and became more abundant at 300 μM Cu^2+^ (Fig. 3b and Supplementary Fig. 4). To determine whether these Cu^2+^-induced particles displayed altered fluorescence properties, we performed fluorescence lifetime imaging microscopy (FLIM) of Venus in the presence of 200 μM Cu^2+^. The images revealed a heterogeneous distribution of fluorescence, with distinct particle and non-particle regions (Fig. 3c and Supplementary Fig. 5). Region-of-interest analysis was then performed by identifying particle regions from the fluorescence intensity map channel and applying the same regions to the corresponding lifetime maps (Supplementary Fig. 6). Using this approach, we found that the pixel-wise fluorescence lifetime (*τ*_pixel_) was shorter in particle regions than in surrounding non-particle regions (Fig. 3c), indicating that the aggregates are associated with altered fluorescence decay behavior.

To further assess the contribution of aggregation to fluorescence inhibition, we measured the fluorescence quantum yield (*Φ*) of Venus before and after removal of Cu^2+^-induced particles. The quantum yield decreased with 50 μM Cu^2+^ addition and declined further with 200 μM Cu^2+^ addition (Fig. 3d). When the 200 μM Cu^2+^ sample was subjected to centrifugation and membrane filtration to remove aggregated particles, the quantum yield increased relative to the sample before this treatment, although it remained lower than that of the Cu^2+^-free sample (Fig. 3d). This partial recovery indicates that the particle-containing fraction contributes to the reduced fluorescence efficiency, while fluorescence inhibition persists in the remaining soluble fraction. To test whether these effects were dependent on Cu^2+^ itself, we next added EDTA to Cu^2+^-treated samples. EDTA progressively restored fluorescence intensity, reduced A_400_, and markedly decreased the number of visible particles (Supplementary Fig. 3), indicating that both fluorescence inhibition and aggregate formation are largely reversible under the conditions evaluated. Collectively, these results indicate that, in addition to promoting excited-state quenching, Cu^2+^ induces reversible aggregation at higher concentrations that contributes to further fluorescence decrease.

### 2.4 Cu^2+^-induced excited-state quenching persists in crystalline state without substantial structural perturbation

Our preceding results demonstrated that Cu^2+^ induces both accelerated excited-state decay and aggregation-associated fluorescence loss in Venus solutions. To further investigate whether Cu^2+^-induced excited-state quenching also occurs in a structurally ordered environment, we examined the fluorescence properties of Venus crystals before and after Cu^2+^ treatment. Fluorescence microscopy revealed an approximately 35% decrease in Venus crystal fluorescence following 10 mM Cu^2+^ treatment (Fig. 4a and Supplementary Fig. 7). This observation demonstrates that Cu^2+^-induced fluorescence inhibition is retained in the crystalline state, where Venus molecules are arranged within an ordered protein lattice. To determine whether fluorescence inhibition in crystals was accompanied by changes in excited-state decay dynamics, we performed FLIM before and after 10 mM Cu^2+^ treatment. The fluorescence lifetime maps revealed a substantial reduction in the *τ*_pixel_ following Cu^2+^ addition (Fig. 4b). Specifically, the fluorescence lifetime decreased by approximately 31%, from 3.92 ns to 2.69 ns. The simultaneous decrease in fluorescence intensity and lifetime indicates that Cu^2+^ accelerates excited-state decay in crystalline Venus, consistent with the excited-state quenching behavior observed in solution. Interestingly, fluorescence intensity and lifetime decreased to a similar extent, by 35% and 31%, respectively. This observation suggests that accelerated excited-state decay is a major contributor to fluorescence inhibition in Venus crystals, where the ordered protein lattice restricts molecular diffusion and limits the formation of large aggregates observed in solution.

**Figure 4.**
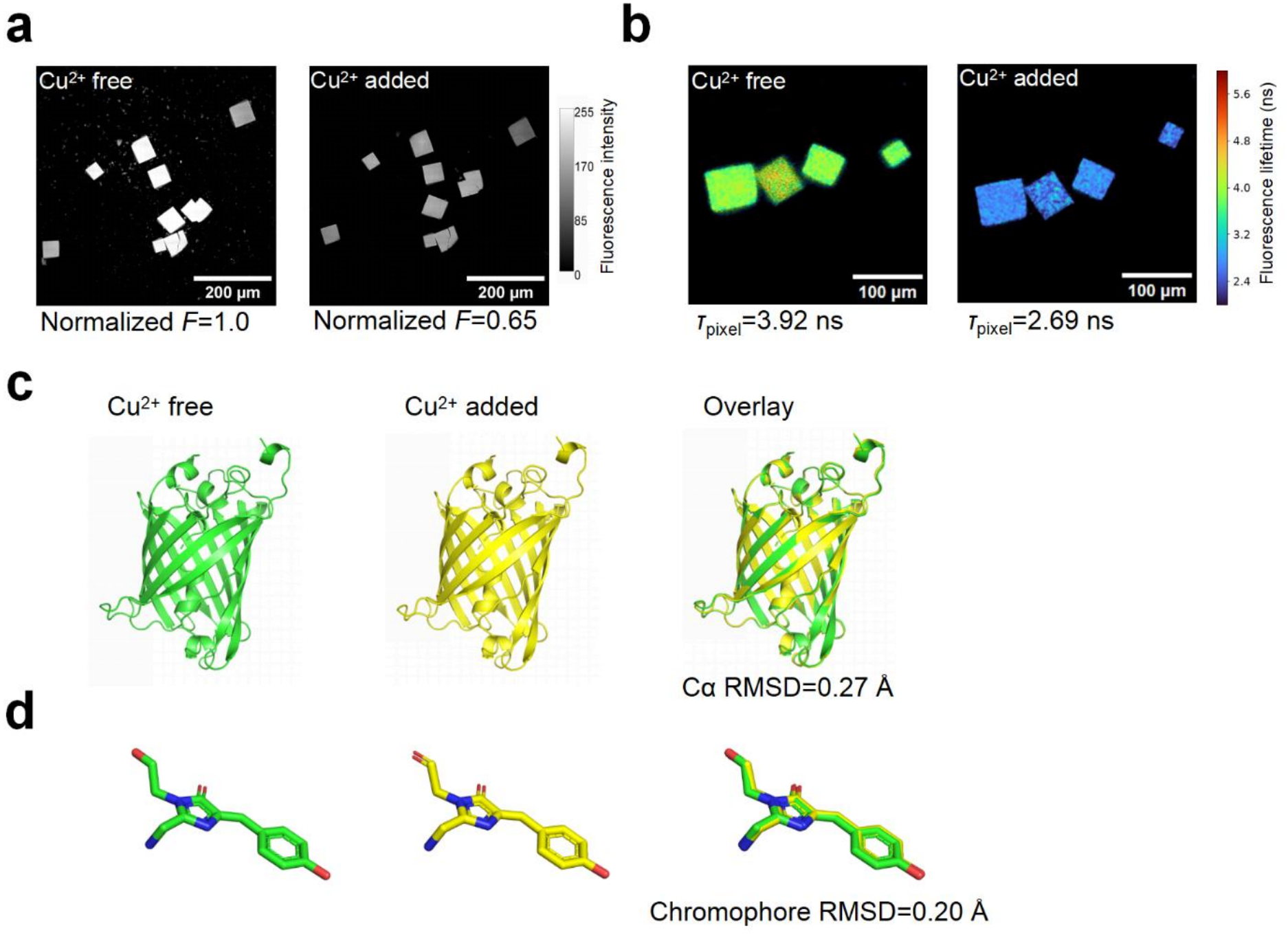
Cu^2+^-induced excited-state quenching persists in crystals without substantial structural perturbation. (a) Representative fluorescence images of Venus crystals before and after addition of 10 mM Cu^2+^. Fluorescence intensity was quantified over 26 crystals from three independent preparations and normalized to the mean intensity of Cu^2+^ free sample. Scale bars, 200 μm. The normalized fluorescence values are indicated below the images. (b) Fluorescence lifetime images of Venus crystals before and after addition of 10 mM Cu^2+^. Pixel-wise fluorescence lifetimes (*τ*_pixel_) were calculated over 4 crystals from a single preparation and are indicated below. In the other two preparations, crystals floated and shifted position after Cu^2+^ addition, so reliable before-and-after comparisons of the same field of view could not be made. Scale bars, 100 μm. (c) Comparison of the Cu^2+^ free and Cu^2+^ added Venus crystal structures and their structural superposition. The Cα RMSD between the two structures was calculated over 233 Cα atoms. (d) Comparison of the chromophores from the Cu^2+^ free and Cu^2+^ added structures. The chromophore RMSD was calculated over 19 atoms following global structural superposition.

We next investigated whether the changes in fluorescence properties were accompanied by structural changes of Venus. To address this question, we compared the crystal structures of Cu^2+^-free and Cu^2+^-treated Venus. Structural superposition revealed a high degree of structural similarity between the two structures, with a Cα root-mean-square deviation (RMSD) of 0.27 Å (Fig. 4c). We further examined the chromophore conformation to determine whether Cu^2+^ treatment induced local structural changes in the chromophore itself. Following global structural superposition, the chromophore RMSD between the two structures was only 0.20 Å, indicating that its geometry remained largely unchanged (Fig. 4d).

Taken together, these results demonstrate that Cu^2+^ induces fluorescence intensity inhibition and accelerated excited-state decay in Venus crystals without substantial changes in the overall protein fold or chromophore conformation. These findings suggest that pronounced static structural changes are not required for Cu^2+^-induced excited-state quenching and prompted us to further investigate the structural basis of Cu^2+^ interactions with Venus.

### 2.5 Crystal structures reveal distinct Cu^2+^ coordination sites in Venus

To further investigate the molecular basis of Cu^2+^ interactions with Venus, we examined the Cu^2+^-treated crystal structure in detail. Crystallographic analysis revealed multiple Cu^2+^ coordination sites distributed across the protein surface and intermolecular interfaces (Fig. 5a). Notably, none of the identified Cu^2+^ ions was located in the immediate vicinity of the chromophore, indicating the absence of direct Cu^2+^ coordination to the chromophore.

**Figure 5.**
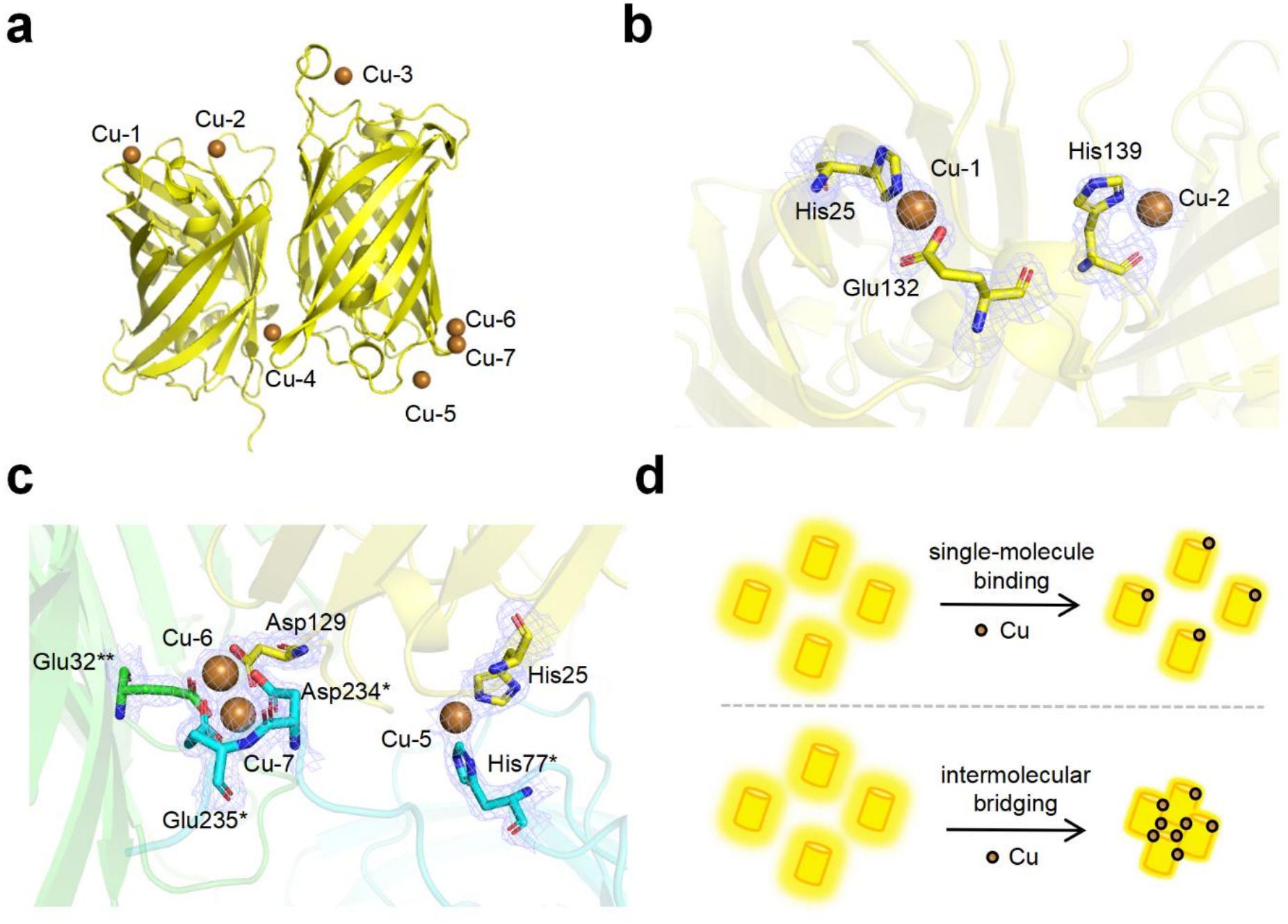
Distinct modes of Cu^2+^ coordination in Venus crystal structures. (a) Crystal structure of a Cu^2+^-bound Venus dimer, showing seven identified Cu^2+^ positions labelled Cu-1 to Cu-7. (b) Close-up views of Cu-1 and Cu-2, illustrating Cu^2+^ coordination by residues within the same molecule. (c) Close-up views of Cu-5, Cu-6 and Cu-7, illustrating Cu^2+^ coordination by multiple neighboring molecules. Different Venus dimer molecules are shown in distinct colors (yellow, green, and cyan). Single (*) and double (**) asterisks denote residues from two distinct neighboring molecules, respectively. (d) Proposed model distinguishing Cu^2+^ binding to single Venus molecules from Cu^2+^-mediated intermolecular bridging, which may promote aggregation.

A closer view of the Cu^2+^-binding sites revealed distinct coordination environments. At Cu-1 and Cu-2, the coordination involved residues belonging to the same Venus molecule, including His25, Glu132 and His139 (Fig. 5b). Cu-3 was coordinated by Asp234 and Glu235, both from the other Venus molecule in the dimer. These sites indicate that Cu^2+^ can interact with surface-exposed residues without connecting neighboring protein molecules. In contrast, Cu-5, Cu-6 and Cu-7 exhibited coordination environments involving residues from multiple adjacent Venus molecules: Cu-5 was coordinated by His25 and His77* from two neighboring molecules. Cu-6 and Cu-7 occupied a shared site coordinated by Asp129, Asp234*, Glu235* and Glu32** from three neighboring molecules within the crystal lattice. Unmarked residues belong to the reference Venus molecule, single and double asterisks denote residues from two distinct neighboring molecules, respectively (Fig. 5c). The involvement of residues from neighboring molecules indicates that Cu^2+^ can form intermolecular coordination bridges between Venus molecules. Another interfacial site, Cu-4, exhibited asymmetric binding with partial occupancy, coordinated by Glu142 and His148 from two Venus molecules (Supplementary Note 1).

Based on these structural observations, we propose two possible modes of Cu^2+^ coordination which may contribute to fluorescence inhibition (Fig. 5d). The first involves Cu^2+^ coordination within single Venus molecules, which may lead to binding-associated quenching. This may explain the parallel decreases in fluorescence intensity and lifetime observed at lower Cu^2+^ concentrations, where pronounced aggregation was not detected (Fig. 2b). Moreover, it may also account for the incomplete recovery of quantum yield after removal of aggregated particles (Fig. 3d). In contrast, the second mode involves Cu^2+^ coordination by residues from multiple molecules. Such intermolecular coordination may promote protein association and contribute to additional aggregation-associated fluorescence loss. These structural observations reveal two distinct modes of Cu^2+^ coordination and may provide a structural basis for interpreting the fluorescence quenching and aggregation observed in Venus.

### 2.6 Structure-guided mutations reduce Cu^2+^ sensitivity in Venus

To investigate the functional significance of the Cu^2+^ coordination sites identified in the crystal structure, we designed a Venus mutant containing nine amino acid substitutions targeting the potential Cu^2+^-coordinating residues named Venus (9m) (Fig. 6a). The substitutions included H25Q, H77Q, H81Q, H139Q, D129N, E132Q, E142Q, D234N and E235Q. Glu32 was left unchanged because substitutions at the other three residues were expected to perturb the shared coordination of Cu-6 and Cu-7. A previous study has shown that His_6_ tag can influence Cu^2+^-induced fluorescence inhibition in near-infrared fluorescent proteins ^[31]^. We therefore compared the Cu^2+^ sensitivity of Venus (9m) with that of Venus (WT) and His_6_-tagged Venus (WT) to investigate how modifications of potential Cu^2+^-coordinating residues affect fluorescence inhibition. Fluorescence measurements revealed that Venus (9m) exhibited a smaller Cu^2+^-dependent decrease in fluorescence intensity than Venus (WT), whereas His_6_-Venus (WT) showed a more pronounced reduction (Fig. 6b). Similarly, fluorescence lifetime measurements showed that Cu^2+^-induced lifetime shortening was also reduced in Venus (9m) but enhanced in His_6_-Venus (WT) compared with Venus (WT) (Fig. 6c). These results indicate that the selected surface residues influence both the fluorescence intensity response and excited-state decay dynamics of Venus upon Cu^2+^ addition. We further assessed Cu^2+^-induced protein aggregation by measuring the proportion of soluble protein remaining after centrifugation. Venus (9m) retained a higher proportion of soluble protein than Venus (WT), whereas His_6_-Venus (WT) exhibited a greater loss of soluble protein with increasing Cu^2+^ concentration (Fig. 6d). Taken together, these results demonstrate that the selected residues influence both excited-state quenching and aggregation tendency. In contrast, the presence of a His_6_ tag enhanced both effects, potentially due to its additional Cu^2+^ coordination capacity. Combined with the preceding structural findings, these results support the conclusion that Cu^2+^ coordination by surface residues may contribute to Cu^2+^-induced fluorescence inhibition through both the excited-state quenching and aggregation-associated processes.

**Figure 6.**
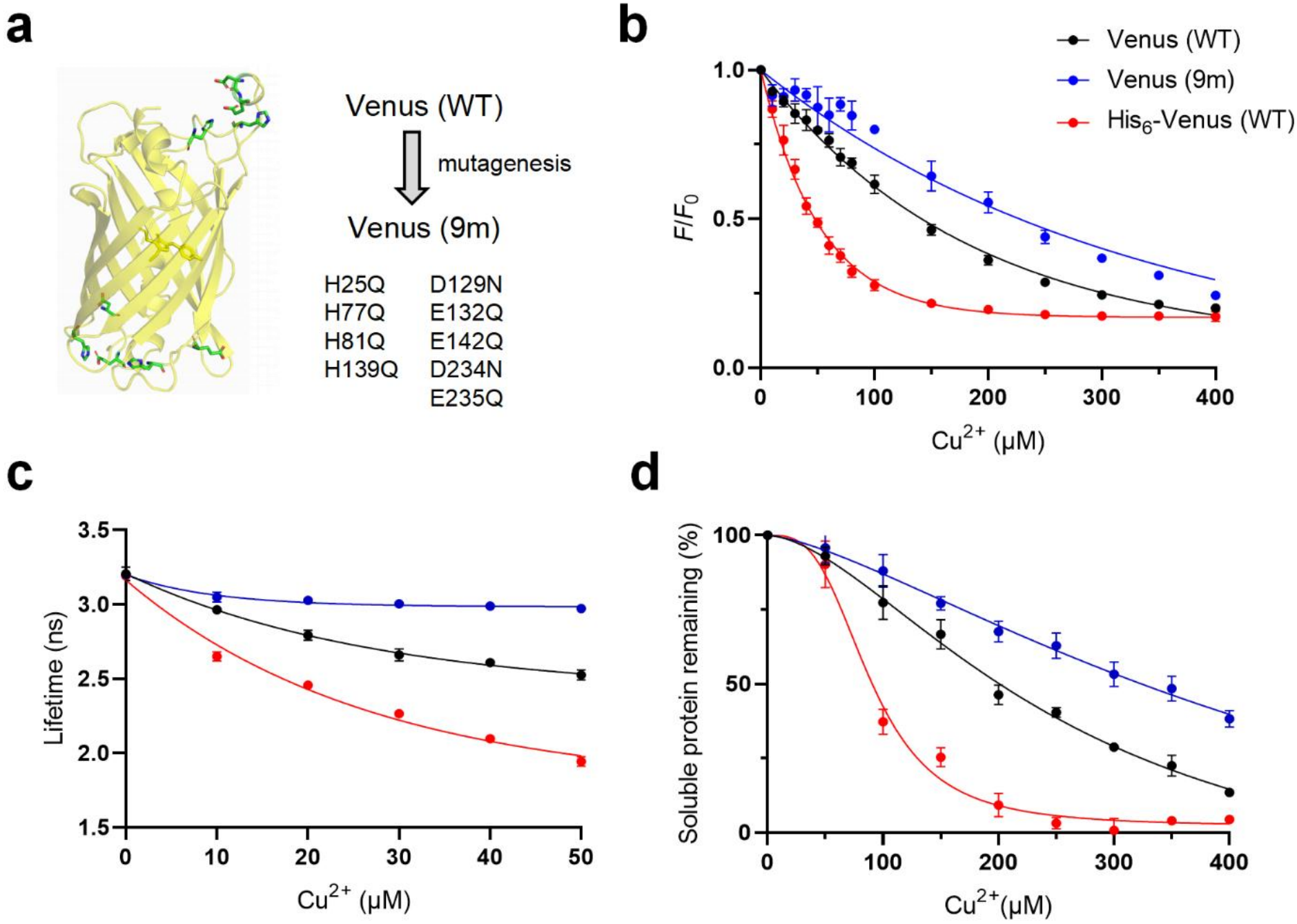
Structure-guided mutations reduced Cu^2+^-induced fluorescence inhibition and aggregation in Venus. (a) Structure-guided design of Venus (9m). The substituted residues are indicated on the structure and listed alongside the mutagenesis scheme. (b) Cu^2+^ concentration-dependent fluorescence responses of Venus (WT), Venus (9m) and His_6_-Venus (WT). Fluorescence intensities are normalized to the corresponding values in the absence of Cu^2+^ (*F*/*F*_0_). Solid lines show fits to a two-phase exponential decay model. The same color coding is used throughout (b–d): black, Venus (WT); blue, Venus (9m); and red, His_6_-Venus (WT). (c) Fluorescence lifetime of the three constructs as a function of Cu^2+^ concentration. (d) Protein concentrations in the supernatant after centrifugation following Cu^2+^ addition, expressed as percentages of the corresponding Milli-Q water controls. Solid lines in (c) and (d) show fits to a dose–response model. The protein concentration was 4.5 μM in all experiments and data were obtained from three independent samples (*n*=3).

## 3 DISCUSSION

### 3.1 Mechanistic insights into Cu^2+^-induced fluorescence inhibition

Our findings suggest two concentration-dependent contributions to Cu^2+^-induced fluorescence inhibition in Venus. At lower Cu^2+^ concentrations, where pronounced aggregation was not detected, fluorescence intensity and lifetime decreased to a similar extent. Together with the increased non-radiative decay rate, these results indicate that accelerated excited-state relaxation is a major contributor to fluorescence inhibition under these conditions. At higher Cu^2+^ concentrations, where pronounced aggregation became evident, fluorescence intensity decreased more substantially than lifetime, accompanied by increased light scattering and aggregate formation. The partial recovery of fluorescence quantum yield after aggregate removal further supports the contribution of aggregation-associated processes to additional fluorescence loss. Moreover, crystallographic analysis revealed two distinct Cu^2+^ coordination modes involving single molecules and neighboring molecules, providing possible structural explanations for these two contributions. We acknowledge that Cu^2+^ coordination and intermolecular interactions observed in crystals may not fully reflect those occurring in solution. Therefore, these structural observations support our proposed model but cannot be used to prove that the same molecular interactions occur in solution. Importantly, structure-guided mutations attenuated Cu^2+^-induced fluorescence intensity loss, lifetime shortening, and also the protein aggregation. These findings provide further functional evidence for the proposed contributions of excited-state quenching and aggregation-associated fluorescence loss caused by Cu^2+^ coordination.

Based on these findings, we propose a concentration-dependent model for Cu^2+^-induced fluorescence inhibition in Venus (Fig. 7). At lower Cu^2+^ concentrations, surface Cu^2+^ interactions may promote binding-associated excited-state quenching by enhancing non-radiative decay. At elevated Cu^2+^ concentrations, Cu^2+^-mediated intermolecular association and aggregation may introduce additional fluorescence loss pathways. These contributions may coexist, with their relative importance varying with Cu^2+^ concentration.

**Figure 7.**
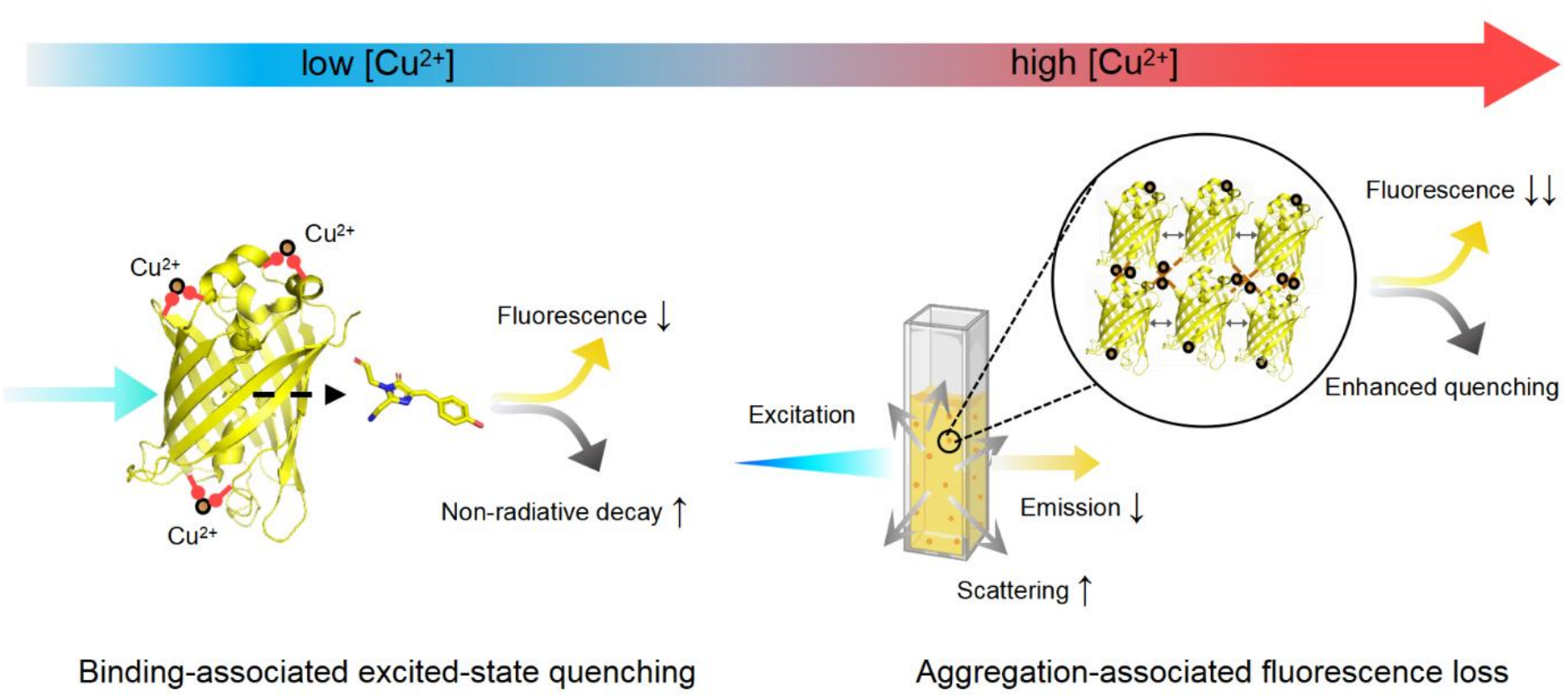
Schematic diagram of proposed model of concentration-dependent Cu^2+^-induced fluorescence inhibition in Venus.

### 3.2 Potential contribution of static quenching

Rahimi et al. (2008) proposed a static quenching mechanism for Cu^2+^-induced fluorescence inhibition in DsRed, based primarily on temperature-dependent Stern–-Volmer analysis and absorption measurements ^[20]^. These observations support a static quenching interpretation but do not conclusively establish this mechanism. In particular, the formation of non-fluorescent complexes was not directly demonstrated. Cu^2+^-dependent lifetime measurements were also not reported, leaving a possible excited-state quenching contribution unresolved.

In the present study, we found that *k*_r,app_ (*Φ*/*τ*) showed a modest, progressive decrease with increasing Cu^2+^ concentration (Fig. 2d). The apparent non-emissive fractions were estimated to be 5.6, 9.0, 9.8, 12.7, and 14.1% at Cu^2+^ concentrations of 10, 20, 30, 40, and 50 μM, respectively. This change indicates a greater relative decrease in *Φ* than in *τ*. Since all quantum yield measurements were performed on the same instrument within a single concentration series, calibration factors are expected to largely cancel in relative comparisons with the Cu^2+^-free control. In addition, the Cu^2+^-only solution showed no positive absorbance signal at 470 nm (Supplementary Fig. 2b) and A_400_ changed little between 0 and 50 μM Cu^2+^. We therefore assumed that direct Cu^2+^ absorption and light scattering had negligible effects over this concentration range. Based on this, one possible explanation for this modest decrease in *k*_r,app_ is the formation of non-emissive Cu^2+^–Venus complexes that absorb excitation light but contribute little detectable fluorescence. This would be consistent with an additional static quenching contribution. Since no Cu^2+^ was observed near the chromophore in the crystal structure, we assumed that the chromophore was not substantially perturbed and the intrinsic radiative rate of the emissive population (*k*_r,em_) remained unchanged. If the fraction of non-emissive complexes is denoted by *f*, the apparent radiative rate constant can be expressed as *k*_r,app_ = (1 − *f*) × *k*_r,em_. Taking the Cu^2+^-free sample as a reference with a negligible non-emissive fraction, *f* can be roughly estimated as *f* = 1 − *k*_r,app_ (Cu)/*k*_r,app_ (0). It should also be noted that a population quenched faster than the instrument response function of the lifetime measurement would be indistinguishable from a truly static non-emissive complex in this analysis, so the estimated fraction reflects the non-emissive population rather than the mechanism by which it forms. As a conclusion, although our present data do not directly establish static quenching, they support the possibility of a non-emissive population and provide a model-based estimate of its fraction.

### 3.3 Limitations and future directions

Nevertheless, several questions remain unresolved. First, among the fluorescent proteins examined, those with longer emission wavelengths appeared to exhibit greater sensitivity to Cu^2+^-induced fluorescence inhibition. However, whether this apparent trend represents a general relationship remains unclear. Systematic comparisons across a broader range of fluorescent proteins are needed to determine whether Cu^2+^ sensitivity is associated with their spectral properties, chromophore structures, or surface metal-binding environments.

Second, although our results support enhanced non-radiative decay upon Cu^2+^ binding, the underlying specific pathway remains unidentified. Possible mechanisms include intersystem crossing (ISC) ^[32]^, photoinduced electron transfer ^[33]^ and others. Future studies using transient absorption spectroscopy, time-resolved phosphorescence and potentially time-resolved EPR could help distinguish these pathways and determine whether Cu^2+^ enhances triplet-state formation. Furthermore, direct measurements of Cu^2+^ binding and systematic analysis of individual coordination-site mutations would help clarify the contributions of specific surface residues to fluorescence quenching and aggregation.

## 4 MATERIALS AND METHODS

### 4.1 Plasmid construction and site-directed mutagenesis

Site-directed mutagenesis was performed by inverse PCR using the pRSETb-Venus plasmid as a template. The Venus nine-residue mutant, Venus (9m), contained nine substitutions: H25Q, H77Q, H81Q, H139Q, D129N, E132Q, E142Q, D234N and E235Q. PCR amplification was performed using KOD-Plus-Neo DNA polymerase (Toyobo) according to the manufacturer’s instructions. Following amplification, plasmid DNA was digested with DpnI (Takara Bio) at 37 °C for 2 h. The amplified products were circularized using T4 DNA ligase (Takara Bio) and transformed into *E. coli* XL10-Gold competent cells. Transformants were selected on LB agar plates containing ampicillin. Plasmid sequences were verified by Sanger sequencing using the BigDye Terminator v1.1 Cycle Sequencing Kit (Thermo Fisher Scientific).

### 4.2 Protein expression and purification

Recombinant proteins were expressed in *E. coli* JM109(DE3) cells. Transformed cells were cultured in 200 mL LB medium supplemented with carbenicillin at 23 °C for 60 h. Cells were harvested by centrifugation at 10,160 × g for 10 min at 4 °C, resuspended in PBS and disrupted using a French press. Cell lysates were clarified by centrifugation at 7,730 × g for 20 min at 4 °C. The resulting supernatants were subjected to a Ni-NTA affinity column (Qiagen). His-tagged proteins were eluted using 100 mM imidazole buffer, followed by buffer exchange into 20 mM HEPES (pH 7.4) using a PD-10 desalting column (Cytiva). For preparation of tag-free proteins, 20 mg of His-tagged protein containing an HRV3C cleavage site was incubated with 100 μL HRV3C protease at 4 °C for approximately 40 h. Following cleavage, the reaction mixture was applied to a Ni-NTA affinity column. The tag-free protein was recovered in the flow-through fraction, concentrated using an Amicon Ultra-4 centrifugal filter unit (10 kDa; Merck Millipore), and further purified by size-exclusion chromatography using a Superdex 200 column connected to an HPLC system (Hitachi). Fractions corresponding to the major monomeric protein peak were collected and pooled for subsequent experiments.

### 4.3 Fluorescence intensity measurements

Fluorescence intensity was measured using a microplate reader (SH-9000, Corona Electric). For metal ion selectivity assays, proteins were prepared in 20 mM HEPES buffer (pH 7.4). Divalent metal ion solutions were prepared from the corresponding chloride salts. For each measurement, 20 μL of 1 mM Ca^2+^, Mg^2+^, Mn^2+^, Fe^2+^, Co^2+^, Ni^2+^, Cu^2+^ or Zn^2+^ solution was loaded into a microplate well, followed by automatic addition of 180 μL of the protein solution. The final concentrations of protein and metal ions were 0.9 μM and 100 μM, respectively. Fluorescence intensity was measured with detection initiated 2 s after dispensing. The excitation and emission wavelengths were 505 and 530 nm for Venus, 470 and 510 nm for EGFP, 420 and 455 nm for mTurquoise2, and 525 and 575 nm for mScarlet-I, respectively. For Cu^2+^-dependent fluorescence measurement, 20 μL of Cu^2+^ solution at different concentrations was loaded into microplate wells, followed by automatic addition of 180 μL of protein solution in 20 mM HEPES buffer (pH 7.4). The final protein concentration was 4.5 μM. Fluorescence intensity was measured using the same endpoint detection procedure.

### 4.4 Fluorescence imaging of protein solutions

Fluorescence images of purified protein solutions were acquired using a FUSION FX (Vilber Lourmat) imaging system. Protein solutions with a final concentration of 4.5 μM were imaged in the absence or presence of 1 mM Cu^2+^. Venus, EGFP and mTurquoise2 were imaged using the 365 nm excitation channel with an exposure time of 2 s, whereas mScarlet-I was imaged using the 480 nm excitation channel with an exposure time of 10 s.

### 4.5 Fluorescence lifetime measurements

Fluorescence lifetime measurements were performed using a Leica confocal microscope equipped with a FLIM module. For solution measurements, 20 μL of Cu^2+^ solution was mixed with 180 μL of protein solution on a glass slide before imaging. The final protein concentration was 4.5 μM. Fluorescence was excited using a pulsed 470 nm laser and emission was collected between 500 and 600 nm. Images were acquired using a 63× oil-immersion objective (NA 1.40), with five-frame averaging. For comparative analysis, fluorescence decay curves were fitted using a single-exponential decay model as an approximation to obtain the fitted fluorescence lifetime (*τ*). Fluorescence lifetime maps were generated from pixel-wise fluorescence lifetime values (*τ*_pixel_).

### 4.6 Fluorescence quantum yield measurements

Fluorescence quantum yields (*Φ*) were determined using a fluorescence quantum yield spectrometer (C11347, Hamamatsu Photonics). Protein solutions (2.7 mL) were mixed with 0.3 mL Cu^2+^ solutions at different concentrations in 20 mM HEPES buffer (pH 7.4). The final protein concentration was 4.5 μM. The excitation wavelength was set to 470 nm. To remove the Cu^2+^-induced aggregates, the protein samples treated with 200 μM Cu^2+^ were centrifuged at 10,960 × g for 2 min. The resulting supernatants were passed through a 0.2 μm membrane filter.

### 4.7 Calculation of apparent decay rate constants

The apparent radiative (*k*_r,app_) and non-radiative (*k*_nr,app_) decay rate constants were calculated from the mean fluorescence quantum yield (*Φ*) and the mean fitted fluorescence lifetime (*τ*) using the following equations: *k*_r,app_ = *Φ*/*τ* and *k*_nr,app_ = (1 − *Φ*)/*τ*, respectively. Standard errors were estimated by first-order propagation of the SEMs of three independently measured *Φ* and *τ*. The resulting propagated standard errors were used as the error bars in Fig. 2d.

### 4.8 Absorption and turbidity measurements

Turbidity was measured using a UV-vis spectrophotometer (U-3900, Hitachi). Venus was mixed with Cu^2+^ at different concentrations in 20 mM HEPES (pH 7.4), with a final protein concentration of 4.5 μM. Absorbance at 400 nm (A_400_) was measured in photometry mode to evaluate Cu^2+^-induced turbidity. Measurements were initiated approximately 15 s after mixing, using an integration time of 5 s.

### 4.9 Dark-field microscopy

Cu^2+^-induced aggregated particles were visualized by dark-field microscopy. Venus solutions were prepared in 20 mM HEPES buffer (pH 7.4) and mixed with Cu^2+^ at different concentrations. The final protein concentration was 4.5 μM. After mixing, 15 μL of each sample was placed on a glass slide and covered with a coverslip. Images were acquired using a Nikon Eclipse Ti2 microscope (Nikon) equipped with a dry dark-field condenser (NA 0.95–0.80), a Plan Fluor 40× objective (NA 0.60) and an iXon Ultra EMCCD camera (Andor). Samples were observed under white-light dark-field illumination.

### 4.10 Quantification of insoluble protein aggregation

Cu^2+^-induced aggregation was quantified by measuring protein concentrations in the supernatant after centrifugation. Protein solutions were prepared in 20 mM HEPES buffer (pH 7.4) and mixed with Cu^2+^ at final concentrations ranging from 0 to 500 μM. The final protein concentration was 4.5 μM. Then, samples were centrifuged at 17,750 × g for 1 min, and the supernatants were immediately collected. Soluble protein concentrations were determined using the Bradford assay. The percentage of soluble protein remaining was calculated as (*C*_s_/*C*_0_) × 100%, where *C*_s_ and *C*_0_ represent the supernatant protein concentrations in Cu^2+^-treated and untreated samples, respectively.

### 4.11 Protein crystallization and Cu^2+^ soaking

Crystallization screening was performed using commercially available crystallization screening kits from Hampton Research, Rigaku Reagents, Molecular Dimensions, and Jena Bioscience, covering a total of 960 conditions. The protein solution (20 mg/mL, 0.1 μL) was mixed with an equal volume of reservoir solution using a mosquito liquid-handling robot (SPT Labtech) and VIOLAMO crystallization plates (VCP-1; AS ONE). Several crystallization hits were obtained, among which condition No. 42 of PEG/Ion II (Hampton Research) yielded crystals suitable for X-ray crystallographic analysis. Venus crystals for diffraction experiments were grown at 25 °C using the hanging-drop vapor-diffusion method, with a drop volume of 4 μL. Crystals were harvested in a solution containing 10 mM CaCl_2_, 10 mM CoCl_2_, 10 mM CdCl_2_, 15% (w/v) PEG 3350, and 10 mM Tris-HCl (pH 7.5). Glycerol was added to a final concentration of 25% (v/v) for cryoprotection. The crystals were mounted on LithoLoops (Protein Wave Corporation) and flash-cooled in liquid nitrogen.

To prepare Cu-bound Venus crystals, crystals were soaked in a Cu^2+^-supplemented cryoprotection buffer containing 10 mM CaCl_2_, 10 mM CoCl_2_, 10 mM CdCl_2_, 18% (w/v) PEG 3350, 10 mM Tris-HCl (pH 7.5), and 25% (v/v) glycerol. To minimize crystal damage caused by Cu^2+^ exposure, the crystals were subjected to stepwise increases in CuCl_2_ concentration (0.5, 1, 2, 4, 6, 8, and 10 mM), with each concentration maintained for 3 h.

### 4.12 X-ray diffraction data collection and structure analysis

X-ray diffraction data were collected at 100 K on beamline BL44XU at SPring-8 (Hyogo, Japan) using an EIGER X 16M detector (Dectris). Diffraction images were indexed, integrated, and scaled using the XDS program package. Initial phases were determined by molecular replacement using MOLREP in the CCP4 program suite, with 1MYW as the search model. Model building and refinement were performed through iterative cycles using COOT and REFMAC5, respectively. Data collection and refinement statistics are summarized in Supplementary Table 1.

To identify the metal ions bound to Venus, anomalous difference Fourier maps were calculated using diffraction data collected at a wavelength of 0.9 Å. Although multiple anomalous peaks corresponding to metal-binding sites were observed, the metal species could not be unambiguously assigned because several different metal ions were present in the crystallization and soaking solutions. Therefore, additional wavelength-dependent anomalous diffraction measurements were performed under reduced X-ray dose conditions using one crystal for each condition. Diffraction data sets were collected at wavelengths of 1.38 and 1.39 Å, as well as 1.60 and 1.61 Å, to identify Cu^2+^ and Co^2+^ based on their anomalous scattering signals (Supplementary Table 2). These measurements enabled the unambiguous assignment of copper and cobalt ions to the corresponding anomalous peaks. Anomalous peaks consistently observed across all data sets were assigned to cadmium ions.

### 4.13 Statistics and Reproducibility

Image processing and quantification were performed using Fiji (ImageJ 2.16.0/1.54p). Data analysis and nonlinear curve fitting were performed using GraphPad Prism (version 11.1.0).

Unless stated otherwise in the figure legends, measurements were performed on independently prepared protein samples. For quantitative analyses, *n* denotes the number of independent samples. All data are presented as mean ± s.d., except in Fig. 2d, where error bars represent propagated standard errors. No statistical tests were used to predefine sample size, and the experiments were not randomized or blinded. The micrographs shown in Figs 3b, 3c, and 4a are representative of three independent preparations with comparable results, presented in Supplementary Figs 4, 5, and 7. The fluorescence lifetime images in Fig. 4b were obtained from a single preparation, because the crystals floated and shifted position after Cu^2+^ addition, which prevented a reliable comparison of the same field in the other two preparations.

## AUTHOR CONTRIBUTIONS

**Ti Wu:** Conceptualization; Methodology; Investigation (protein engineering, photophysical measurements, and imaging experiments); Formal analysis; Writing – original draft. **Ryosuke Nakashima:** Investigation (crystallization, X-ray data collection, and structure determination); Writing – review & editing. **Yuki S. Kato:** Investigation (fluorescence lifetime measurements). **Mitsuru Hattori:** Formal analysis. **Tetsuichi Wazawa:** Formal analysis. **Kunihiko Nishino:** Writing – review & editing. **Takeharu Nagai:** Conceptualization; Methodology; Writing – review & editing.

## ACKNOWLEDGEMENTS

This work was supported by JSPS KAKENHI (grant nos. 26H02369, 25H02457, and 24K21947 to T.N., 22K05153 to M.H.), MEXT (grant no. 18H05410 to T.N.), JST CREST (grant no. JPMJCR20H9 to T.N.), JST ACT-X (grant no. JPMJAX26L8 to Y.S.K.), and Takeda Science Foundation (grant no. 2024037399 to M.H.). T.W. gratefully acknowledges scholarship support from the Kobayashi Foundation Group. This work was performed using beamline BL44XU at SPring-8 under the Collaborative Research Program of Institute for Protein Research, The University of Osaka. Diffraction data were collected at the IPR beamline BL44XU at SPring-8 (Harima, Japan) (proposal nos. 2026A6917 and 2026B6917).

## DATA AVAILABILITY STATEMENT

The atomic coordinates and structure factors for the Cu^2+^-free and Cu^2+^-bound Venus structures have been deposited in the Protein Data Bank under accession codes 48UI and 48UJ. Previously published structures used in this study are available under accession codes 1MYW, 3AKO and 6SM0. All other data supporting the findings of this study are available from the corresponding author upon reasonable request.

