## Supplementary Information for "Excited-State Quenching and Aggregation Contribute to Cu^2+^-Induced Fluorescence Inhibition in the Fluorescent Protein Venus"

Email: ng1@sanken.osaka-u.ac.jp

| PDB ID | 48UI | 48UJ |
| --- | --- | --- |
| | Cu free | 10 mM $CuCl_2$ |
| **Data collection** | | |
| Light source | BL-44XU/SPring-8 | BL-44XU/SPring-8 |
| Space Group | $C2$ | $C2$ |
| wavelength (Å) | 0.900 | 0.900 |
| Cell dimensions | | |
| a, b, c (Å) | 121.36 38.757 111.58 | 121.65 37.822 113.35 |
| α, β,γ (°) | 90.00 121.79 90.00 | 90.00 121.76 90.00 |
| Resolution (Å) | 1.65<br>(1.75-1.65)* | 1.50<br>(1.59-1.50) |
| Number of reflections | | |
| Observed/Unique | 360298/53801 | 487811/71248 |
| Redundancy | 6.70 (6.96) | 6.85 (6.77) |
| Completeness | 99.3 (98.8) | 99.6 (99.2) |
| $R_{merge}$ (%) | 8.4 (120.9) | 7.5 (86.6) |
| $R_{meas}$ (%) | 9.1 (130.7) | 8.1 (93.8) |
| $R_{pim}$ (%) | 3.6 (43.4) | 3.1 (44.4) |
| $I/\sigma(I)$ | 14.12 (2.88) | 12.59 (1.88) |
| $CC_{(1/2)}$ | 99.7 (84.1) | 99.8 (78.3) |
| **Refinement** | | |
| $R_{work}/R_{free}$ | 18.35/21.79 | 18.00/20.74 |
| Number of atoms | | |
| Macromolecules | 3663 | 3720 |
| Ions | 48 | 51 |
| Waters | 178 | 290 |
| Average B-factor for | | |
| Macromolecules ($Å^2$) | 35.5 | 25.3 |
| Ions ($Å^2$) | 27.0 | 23.9 |
| Waters ($Å^2$) | 37.7 | 32.4 |
| R.m.s. deviations in | | |
| Bond lengths (Å) | 0.0086 | 0.0100 |
| Bond angles (°) | 1.70 | 1.85 |
| Ramachandran Plot | | |
| favoured | 447 (98.9%) | 449 (98.0%) |
| allowed | 5 (1.1%) | 9 (2.0%) |
| outlier | 0 (0.0%) | 0 (0.0%) |

*The numbers in parentheses are given for the highest resolution shells.

**Supplementary Table 1. Data collection and crystallographic analysis.**

| | Cu free | | 10 mM $CuCl_2$ | |
|---|---|---|---|---|
| Light source | BL-44XU/SPring-8 | | BL-44XU/SPring-8 | |
| Space Group | $C2$ | | $C2$ | |
| wavelength (Å) | 1.600 | 1.610 | 1.380 | 1.390 |
| Resolution (Å) | 3.5<br>(3.71-3.50)* | 3.5<br>(3.71-3.50) | 3.5<br>(3.71-3.50) | 3.5<br>(3.70-3.50) |
| Cell dimensions | | | | |
| a, b, c (Å) | 121.46 38.75<br>111.47 | 122.01 38.93<br>111.68 | 121.99 37.88<br>113.30 | 122.36 37.97<br>113.34 |
| α, β,γ (°) | 90.00 121.73<br>90.00 | 90.00 121.82<br>90.00 | 90.00 121.67<br>90.00 | 90.00 121.57<br>90.00 |
| Number of reflections | | | | |
| Observed/Unique[§] | 32467/10742 | 39326/11029 | 36374/10720 | 38741/10930 |
| redundancy | 3.02 (3.13) | 3.57 (3.68) | 3.39 (3.53) | 3.54 (3.62) |
| Completeness | 97.8 (98.7) | 99.2 (98.8) | 97.7 (97.9) | 98.7 (98.7) |
| $R_{merge}$ | 10.6 (17.9) | 5.6 (8.2) | 6.6 (9.5) | 3.0 (3.6) |
| $R_{meas}$ | 12.9 (21.5) | 6.6 (9.6) | 7.9 (11.1) | 3.5 (4.3) |
| $I/\sigma(I)$ | 18.72 (15.85) | 20.52 (15.35) | 24.54 (21.86) | 34.14 (28.73) |
| $CC_{(1/2)}$ | 97 (87.6) | 99.5 (99.3) | 99.0 (98.9) | 99.8 (99.8) |
| $CC_{anom}$ | 47 (25) | 38 (9) | 47 (27) | 43 (33) |
| $\langle \lvert\Delta F\rvert/\sigma(\Delta F) \rangle$ | 1.266 (0.918) | 1.115 (0.794) | 1.262 (0.970) | 1.202 (1.086) |

*The numbers in parentheses are given for the highest resolution shells.

[§]Friedel pairs are treated as different reflections.

The 1.60/1.61 and 1.38/1.39 Å datasets were each collected from a single crystal.
Data for anomalous difference Fourier map calculation were truncated at 3.5 Å resolution, where the anomalous signal ($CC_{anom}$) remained significant.

**Supplementary Table 2. Statistics for the wavelength-dependent anomalous data sets.**

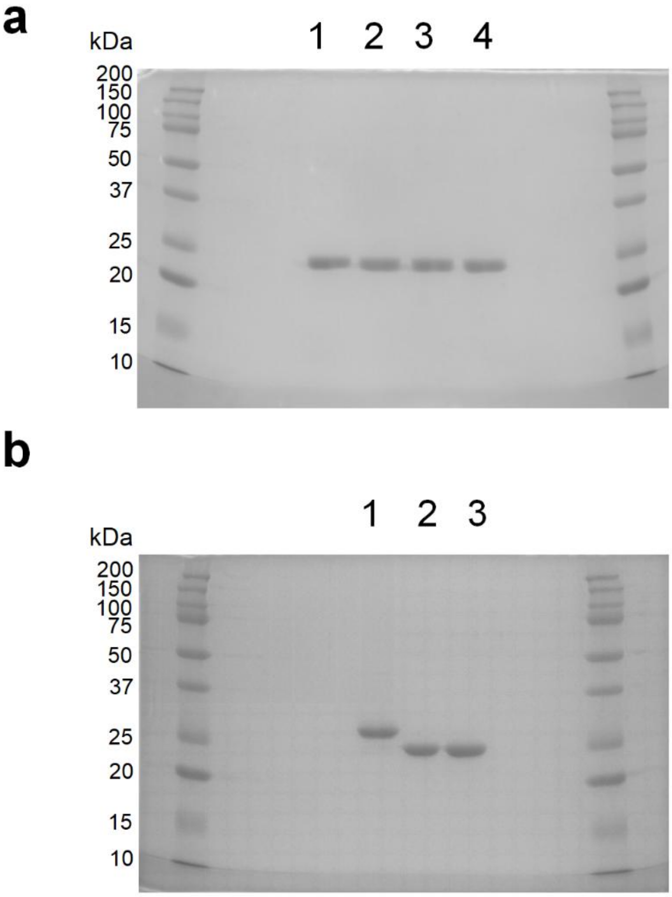


**Supplementary Figure 1. SDS–PAGE analysis of purified proteins.**

(a) Lane 1, mTurquoise2; lane 2, EGFP; lane 3, Venus (WT); lane 4, mScarlet-I. (b) Lane 1, $His_6$-tagged wild-type Venus ($His_6$-Venus (WT)); lane 2, Venus (WT); lane 3, Venus nine-residue mutant (Venus (9m)).

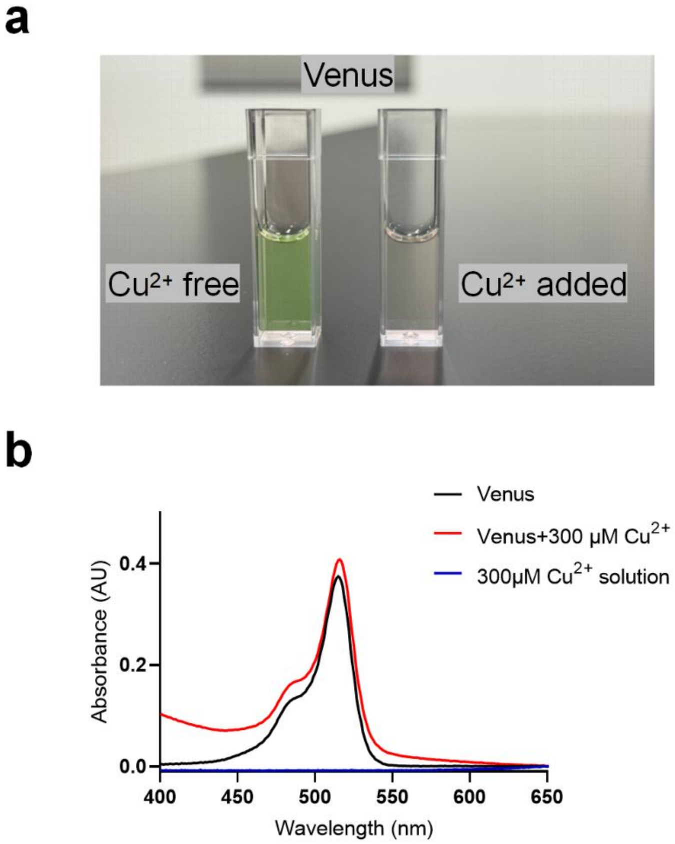


**Supplementary Figure 2. Changes in the appearance and absorption spectrum of Venus upon $Cu^{2+}$ addition.**

(a) Representative photograph of 4.5 μM purified Venus solutions in the absence (left) and presence (right) of $Cu^{2+}$. (b) Absorption spectra of 4.5 μM purified Venus in the absence (black) and presence (red) of 300 μM $Cu^{2+}$, and a 300 μM $Cu^{2+}$ solution without protein (blue).

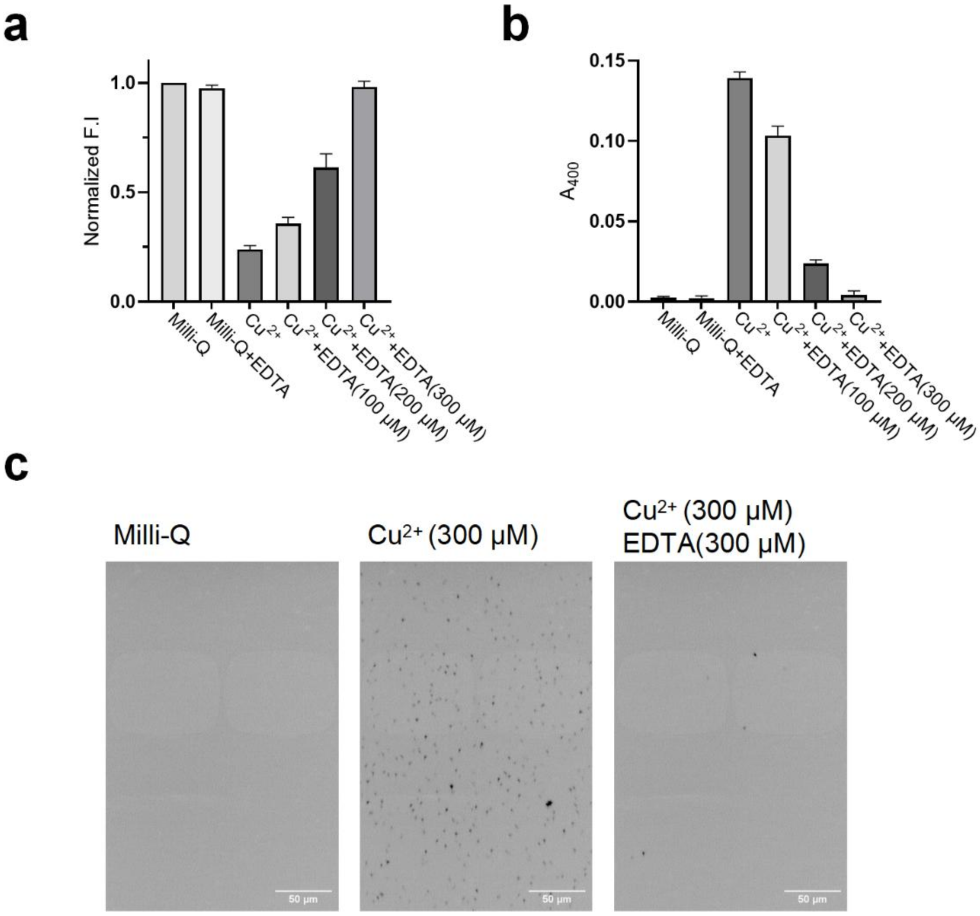


**Supplementary Figure 3. EDTA reverses $Cu^{2+}$-induced fluorescence inhibition and aggregation.**

(a) Normalized fluorescence intensities of Venus in the Milli-Q water control, with 300 μM EDTA alone, with 300 μM $Cu^{2+}$ alone, or with 300 μM $Cu^{2+}$ followed by the indicated concentrations of EDTA. (b) Absorbance at 400 nm ($A_{400}$) under the same treatment conditions ($n$=3). (c) Dark-field microscopy images of the sample treated with Milli-Q water as control, the sample treated with 300 μM $Cu^{2+}$ alone and the sample treated with 300 μM $Cu^{2+}$ followed by 300 μM EDTA. Scale bars, 50 μm. The Venus concentration was 4.5 μM in all samples.

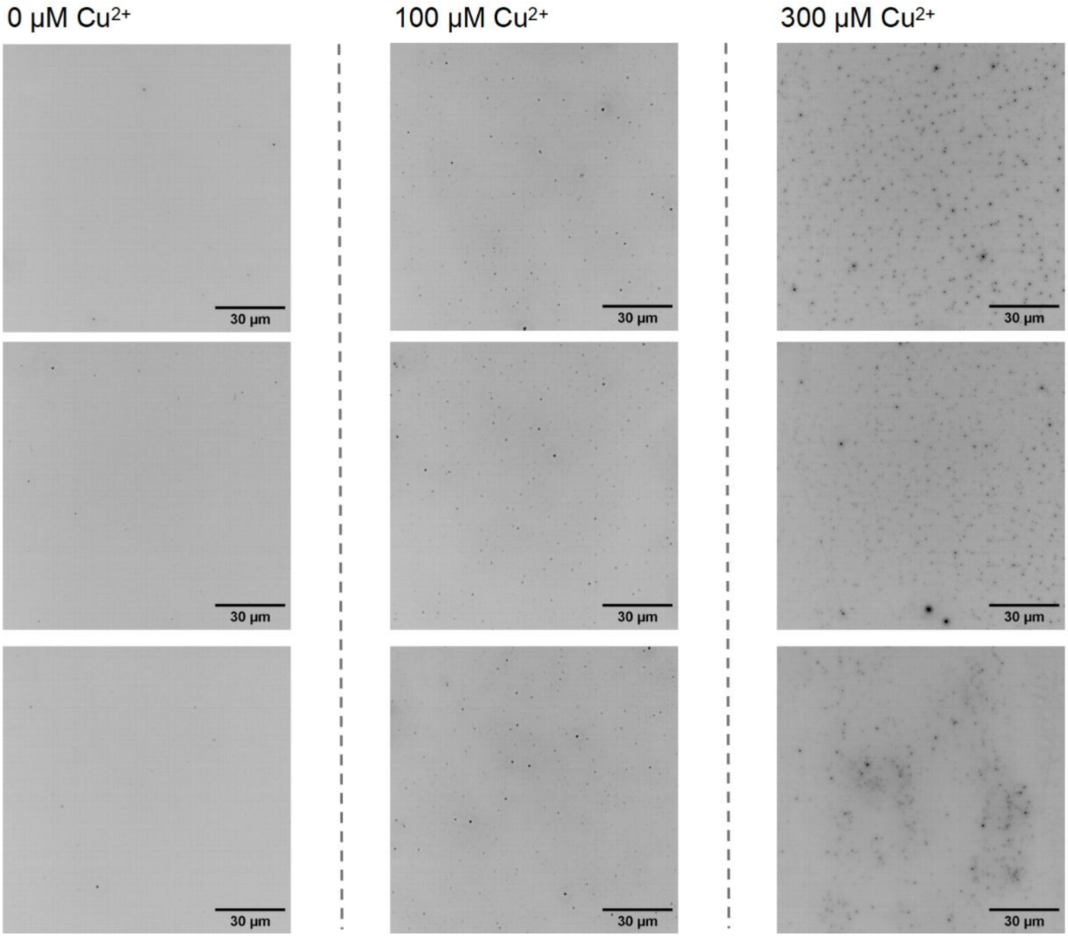


**Supplementary Figure 4. $Cu^{2+}$-induced formation of aggregate particles in Venus solutions observed by dark-field microscopy.**

Dark-field microscopy images of 4.5 µM Venus in the presence of 0, 100, or 300 µM $Cu^{2+}$. Three independently prepared samples are shown for each condition. Images were acquired immediately after mixing Venus with $Cu^{2+}$, without further incubation. Scale bars, 30 µm.

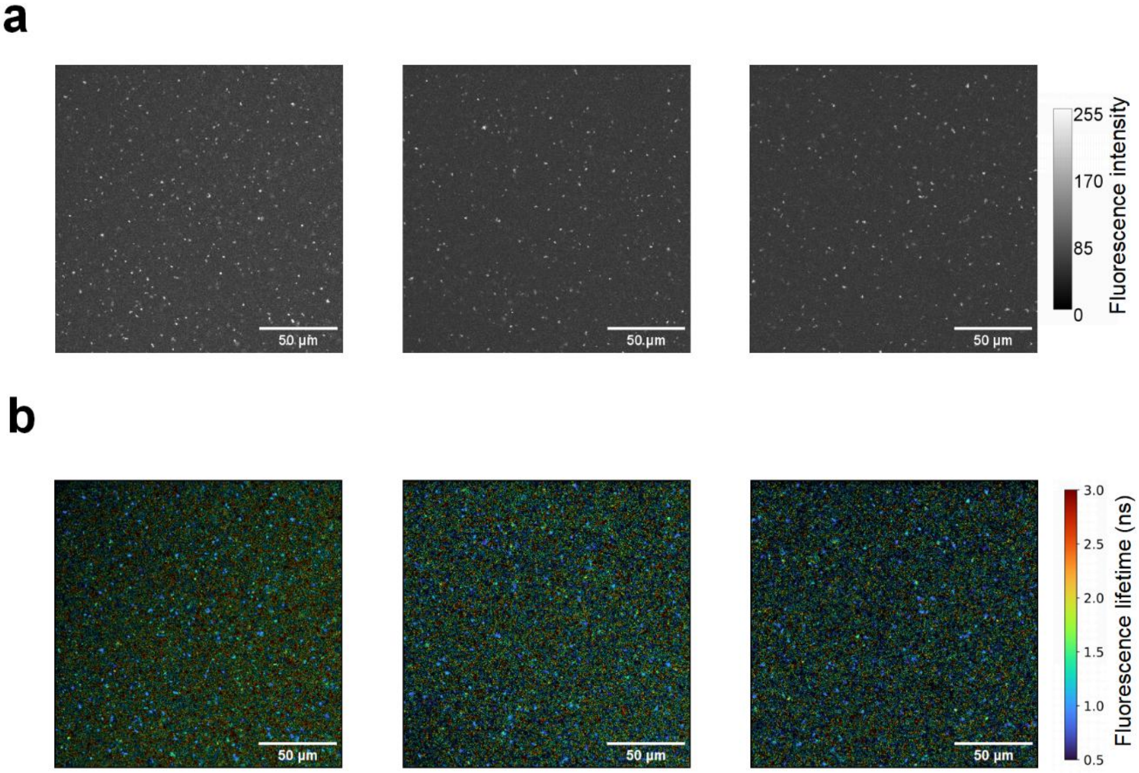



**Supplementary Figure 5. Fluorescence intensity and lifetime imaging of Venus following $Cu^{2+}$ treatment.**

(a) Fluorescence intensity images of 4.5 µM purified Venus treated with 200 µM $Cu^{2+}$. (b) Corresponding fluorescence lifetime images acquired by lifetime channel. Three independent measurements are shown. Scale bars, 50 µm.

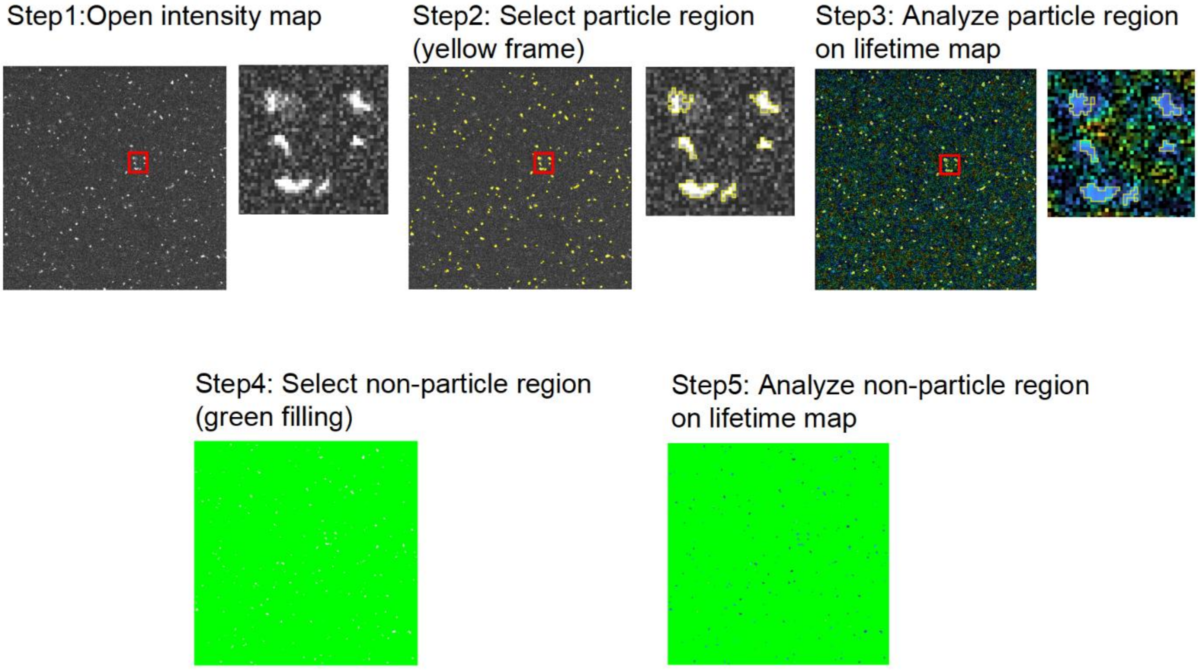


**Supplementary Figure 6. Workflow for fluorescence lifetime analysis of particle and non-particle regions in a heterogeneous sample.**

Particle regions were identified from the fluorescence intensity map using Fiji (ImageJ), with an intensity threshold of 4000 applied to all samples. The identified particle regions were selected as regions of interest (ROIs, yellow outlines) without any size filtering. The corresponding ROIs were then applied to the fluorescence lifetime map for lifetime analysis. Non-particle regions were defined as the areas outside the particle ROIs (green filling) and analyzed on the same fluorescence lifetime map. Pixels with zero lifetime values were excluded from the quantitative analysis of both particle and non-particle regions.

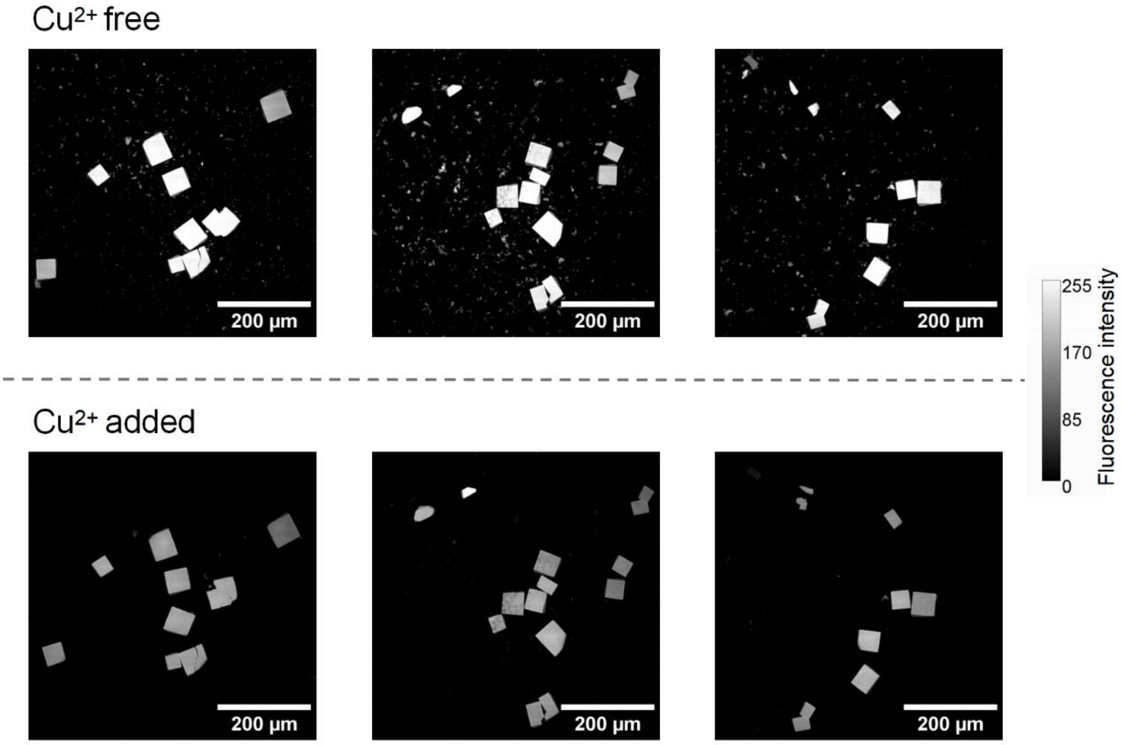


**Supplementary Figure 7. Fluorescence intensity of Venus crystals before and after $Cu^{2+}$ addition.**

Fluorescence images of Venus crystals before (top row) and after (bottom row) addition of 10 mM $Cu^{2+}$. Each column shows corresponding images of the same field of view. Fluorescence intensity analysis was performed on 9, 10 and 7 crystals from the samples shown in the left, middle and right columns, respectively. Scale bars, 200 µm.

### Supplementary Note 1

In the determined crystal structure of Venus (PDB ID: 48UI for $Cu^{2+}$-free and 48UJ for $Cu^{2+}$-treated), the asymmetric unit contains two Venus molecules (chains A and B), which form a dimer. Although no substantial differences are observed between the molecular structures of chains A and B themselves, their relative arrangement within the dimer does not exhibit exact twofold symmetry.

At the dimer interface, Cu-4 was found to be coordinated between E142 (chain A) and H148 (chain B). In contrast, no corresponding $Cu^{2+}$ density was observed at the corresponding position on the opposite side of the interface, between E142 (chain B) and H148 (chain A). Furthermore, the occupancy of Cu-4 was approximately 60%, indicating that this binding site was not fully occupied.

H148 is an important residue involved in the fluorescent properties of Venus. In the absence of Cu binding, H148 faces the interior of the β-barrel, whereas H148 involved in Cu-4 coordination adopts an outward-facing conformation in the present structure. This outward-facing conformation of H148 is not unprecedented; it has also been reported in the crystal structure of chromophore-modified Venus (PDB ID: 6SM0). Therefore, the outward-facing conformation of H148 itself can be considered one of the structural states accessible to Venus, rather than a conformation unique to the $Cu^{2+}$-bound structure.

Previously reported crystal structures of Venus exhibit different characteristics in their dimer arrangements. In the crystal structure of Venus (PDB ID: 1MYW), the asymmetric unit contains one molecule, and the dimer is formed through crystallographic twofold symmetry. In the structure of split Venus (PDB ID: 3AKO), four monomers (chains AB, EF, CD, and GH) form two dimers (ABEF and CDGH). The Cα RMSDs between the two dimers were 0.420 and 0.423 Å, depending on their relative orientations. When each dimer was superimposed onto itself after exchanging the positions of its two monomers, the RMSDs were 0.294 Å for ABEF and 0.223 Å for CDGH. In contrast, the corresponding RMSD for the dimer observed in the present structure (PDB ID: 48UJ), calculated after exchanging the positions of chains A and B, was 0.801 Å. These comparisons indicate that none of the previously reported structures exhibits a dimer arrangement that reproduces the Cu-4 binding site observed between E142 (chain A) and H148 (chain B) in the present structure.

In the present structure, Cu-4 was observed at only one of the two interfaces within the dimer, with a partial occupancy of approximately 60%. This asymmetry suggests that Cu-4 binding is likely to represent a structure specific interaction dependent on a particular dimer arrangement in the crystal. Moreover, although the outward-facing conformation of H148 has also been reported in 6SM0, this does not exclude the possibility that $Cu^{2+}$ binding stabilizes this conformation or influences the fluorescence properties of Venus. Furthermore, the Venus (9m) mutant contains the E142Q substitution, which may disrupt Cu-4 coordination, together with eight additional substitutions. Therefore, the reduced $Cu^{2+}$ sensitivity of Venus (9m) cannot be attributed specifically to the disruption of Cu-4 binding or the associated H148 reorientation. The present data do not establish whether H148 reorientation contributes to $Cu^{2+}$-induced fluorescence quenching in solution. Individual mutations at H148 and E142, combined with photophysical characterization, could help clarify the functional significance of this binding site.
